# The aging gingiva: leaky mitochondria fuel a fibroblast-macrophage chat

**DOI:** 10.64898/2026.12.21.775848

**Authors:** Sonia Batan, Tae J Lee, Shantiece Dawson, Melkamu Tirago, Ashok Sharma, Erivan S. Ramos-Junior, Ana Carolina Morandini

## Abstract

**Objective:** Aging is characterized by cell damage hallmarks, including mitochondrial dysfunction; however, the mechanisms driving changes in mitochondrial fitness and cellular composition in gingiva remain unclear. This study investigated age-associated gingival cellular composition, characterizing the nature of mitochondrial dysfunction, and adenosine triphosphate (ATP) leakage intersection, uncovering new hallmarks of the aging gingiva and unveiling fibroblast–macrophage communication related to ATP leakage.

**Methods:** Gingival tissues from young and old mice were analyzed using single-cell RNA sequencing (scRNA-seq). Mitochondrial function and oxidative stress were assessed using molecular, biochemical, and imaging approaches. Validation of scRNA-seq was performed through gene and protein expression. Fibroblast-macrophage interaction was revealed through CellChat and Metabolite-mediated Cell Communication Modeling by Single Cell Transcriptome (MEBOCOST)-based analysis.

**Results:** Aging was associated with increased proportions of fibroblasts, epithelial cells, macrophages, and T cells, decreased proportions of B cells and endothelial cells, and increased expression of mitochondrion-associated genes and selected electron transport chain proteins. Gene ontology and KEGG pathway analysis revealed enrichment of purinergic and mitochondrial pathways with aging. Old gingival fibroblasts showed significant upregulation of purinergic signaling-related genes, reduced mitochondrial spare respiratory capacity and membrane potential, and increased oxidative protein damage and ATP levels. Connexin 43 (Cx43) ATP-releasing channels were significantly increased in aged gingival fibroblasts and co-localized with mitochondria. Aging was also associated with increased senescence-associated gene-expression scores using SenMayo signature in fibroblasts and macrophages, with increased expression of ATP ligand channel *P2rx7* in macrophages, and increased fibroblast–macrophage interaction strength. MEBOCOST analysis predicted ATP–*P2rx7* communication from fibroblast to macrophages.

**Conclusions:** Gingival aging is characterized by mitochondrial dysfunction and oxidative stress. Increased Cx43 and ATP leakage in old fibroblasts, together with predicted ATP-*P2rx7*-mediated fibroblast–macrophage communication, suggests a potential link between mitochondrial dysfunction and ATP leakage in the aging gingiva.

## Introduction

Aging is associated with progressive changes in tissue structure, cellular function, and immune regulation that can compromise tissue homeostasis and regenerative capacity. Among the recognized hallmarks of aging, mitochondrial dysfunction contributes to age-associated alterations in cellular function and tissue homeostasis (Desler et al. 2012; López-Otín et al. 2023). The periodontium undergoes several age-associated changes, including alterations in gingival connective tissue, reduced wound-healing capacity, changes in extracellular matrix organization, and altered immune responses (Furukawa et al. 2022; Guo et al. 2024). Gingival fibroblasts, which are major resident cells of the gingival connective tissue, maintain extracellular matrix integrity, regulate tissue repair, and coordinate local inflammatory responses. Previous studies have demonstrated that fibroblasts derived from aged individuals exhibit reduced proliferation, migration, collagen synthesis, and wound-healing capacity (Kim et al. 2021; Páez et al. 2020). Senescent gingival fibroblasts also exhibit altered inflammatory, proliferative, and cytoskeletal responses. Aging is also associated with changes in macrophage function and inflammatory regulation, suggesting that interactions between resident stromal and immune cells may contribute to age-related alterations in periodontal homeostasis (Villalobos et al. 2022).

Mitochondria are central regulators of cellular metabolism, energy production, and redox homeostasis. Age-associated mitochondrial alterations, including changes in mitochondrial biogenesis, dynamics, mitophagy, and oxidative phosphorylation, can contribute to increased reactive oxygen species production and cellular dysfunction (Morandini and Ramos-Junior 2024). Mitochondrial dysfunction and cellular senescence are closely interconnected and may contribute to progressive tissue deterioration during aging (Miwa et al. 2022). Emerging evidence also highlights the importance of mitochondrial function in oral health and periodontal inflammation, where alterations in mitochondrial metabolism and oxidative stress may influence gingival fibroblast function and bone resorption (Paladines et al. 2023; Ramos-Junior et al. 2023). Our previous study demonstrate nucleoside signaling through adenosine receptor can promote mitochondrial protection and cellular resilience in gingival fibroblasts (Morandini et al. 2025). However, the relationship between mitochondrial alterations and the regulation of gingival cell signaling during aging remains incompletely understood. Specifically, how changes in mitochondrial function influence extracellular signaling pathways and communication between resident gingival cells warrants further investigation.

Purinergic signaling represents an important mechanism through which cells communicate in response to extracellular nucleotides, particularly adenosine triphosphate (ATP). Extracellular ATP acts as a danger signal through P2 purinergic receptors, including P2X ion channels and P2Y G protein-coupled receptors, and regulates inflammatory responses, cellular activity, and tissue homeostasis (Di Virgilio et al. 2017; Dosch et al. 2018). ATP can be released through several mechanisms, including connexin and pannexin channels. Connexin 43 (Cx43) is an important gap junction protein expressed in gingival fibroblasts and can also form hemichannels that facilitate ATP release into the extracellular environment (Miwa et al. 2022; Tarzemany et al. 2017). Beyond its established role in gap junctional communication, Cx43 also exhibits gap junction-independent functions, including hemichannel-mediated signaling and mitochondrial regulation (Zhu 2022).

In this study, we investigated age-associated changes in gingival cellular composition, mitochondrial function, oxidative stress, and purinergic signaling using young and old mouse gingival tissues. Single-cell RNA sequencing (scRNA-seq) was used to characterize age-associated transcriptional changes and identify alterations across gingival cell populations and fibroblast states. We further examined mitochondrial respiratory function, ATP levels, and Cx43 expression in gingival fibroblasts. Finally, we investigated potential fibroblast–macrophage communication using CellChat (Jin et al. 2021) and metabolite mediated cell-cell communication through MEBOCOST (Zheng et al. 2025), and characterized *Gja1*-associated signaling in fibroblasts with predicted ATP–*P2rx7* communication between fibroblasts and macrophages. Our findings revealed that aging-associated mitochondrial dysfunction is accompanied by changes in Cx43-associated channels in gingival fibroblasts, which potentially contribute to higher ATP leakage and increased fibroblast-macrophage interaction.

## Materials and Methods

Animal procedures were conducted in accordance with institutional guidelines for the care and use of laboratory animals and were approved by the Institutional Animal Care and Use Committee (IACUC) of Augusta University (Protocol No. 2021-1054). Mitochondrial function, oxidative stress, and purinergic signaling were assessed experimentally, while scRNA-seq and cell–cell communication was analyzed using Seurat, CellChat, and MEBOCOST. Detailed materials and methods are provided in the Appendix.

## Results

### Age-associated changes in gingival cellular composition with enrichment of purine nucleotide signaling and mitochondrial pathways

Single-cell RNA sequencing (scRNA-seq) workflow of young and old gingival tissues is shown in Fig.1A. The UMAP visualization of Young and Old gingival tissues is presented in Fig. 1B. The scRNA-seq identified 12 major cell populations, including B cells, endothelial cells, epithelial cells, fibroblasts, macrophages, muscle progenitors, neural-like cells, neutrophils, pericytes, and T-cell subsets (Fig. 1C). Following quality control and filtering, 10,480 cells from young mice and 10,788 cells from old mice were retained for downstream analysis. Quality-control metrics and filtering of single-cell data are shown in Appendix Fig. 1A–B. Principal component selection and cell-type annotation based on established marker genes are shown in Appendix Fig. 1C–E. Aged gingiva demonstrated changes with increased representation of fibroblasts, epithelial cells, macrophages, and T-cell populations, alongside significant reduction in B cells (Fig. 1D). Functional enrichment analysis revealed age-associated transcriptional changes in purine nucleotide metabolism, mitochondrial organization, oxidative phosphorylation, and ATP biosynthesis, with additional enrichment of mitochondrial respiratory chain components and ATPase-related functions. Purine nucleotide metabolism and mitochondrial organization, indicated with red stars were the two most significantly enriched biological processes in old versus young samples (Fig. 1E). KEGG pathway analysis further identified PI3K–Akt, oxidative phosphorylation, TNF, HIF-1, gap junction, glutathione metabolism, and endoplasmic reticulum protein-processing pathways (Fig. 1F). PCA of mitochondrial and purinergic pathway signatures demonstrated distinct age-associated intragroup patterns with a clear separation of young and old samples, and both mitochondrial and purinergic signatures shifting toward higher PC2 values in the old gingival sample (Fig. 1G).

**Figure 1.**
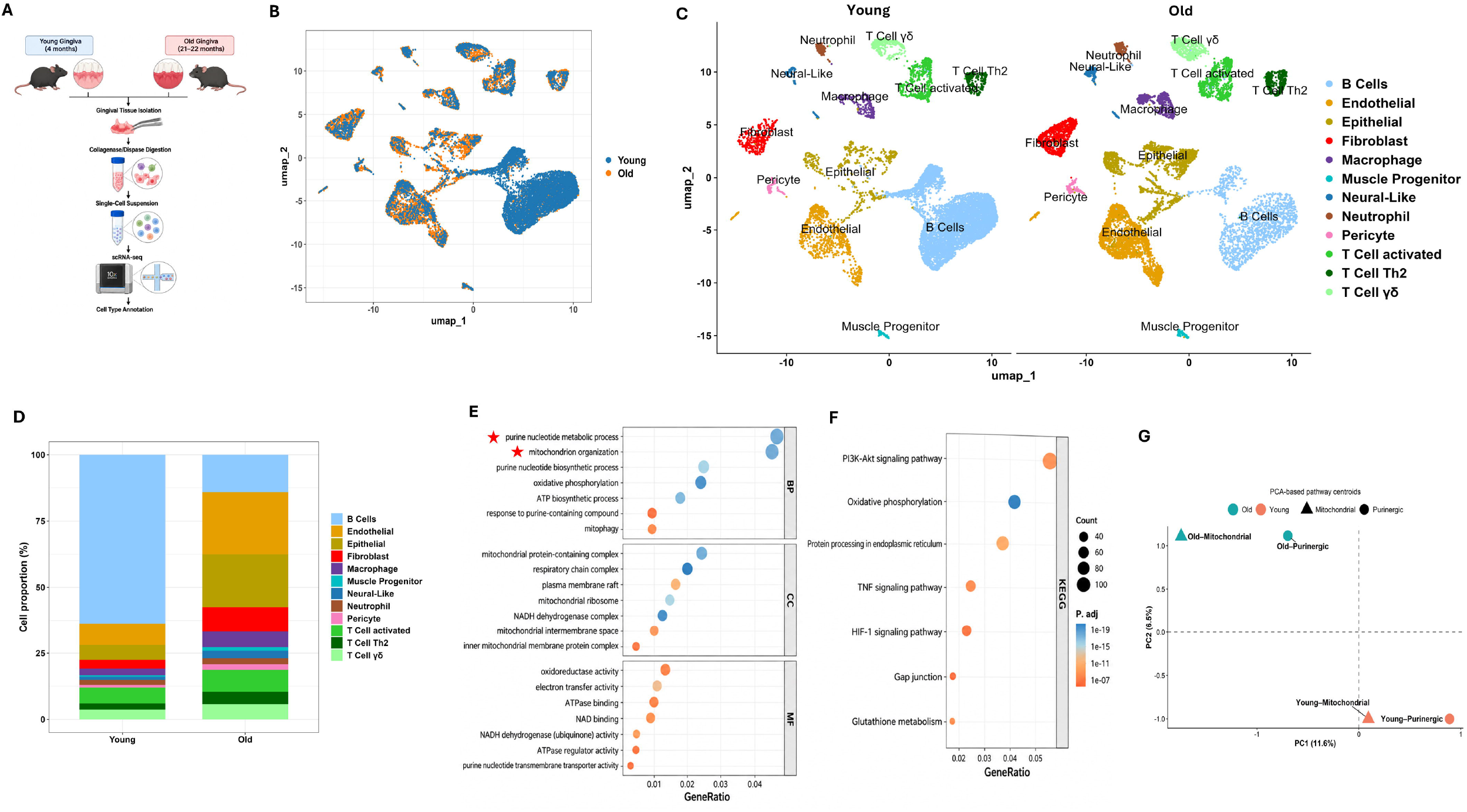
Single-cell transcriptomic landscape of young and old gingival tissues. (A) Experimental workflow illustrating gingival tissue collection from young (4 months) and old (21-22 months) mice, followed by tissue dissociation, collagenase digestion, single-cell suspension preparation, scRNA-seq, and cell-type annotation. (B) UMAP visualization of the integrated single-cell transcriptomic dataset showing the distribution of cells from young and old gingival tissues. Cells are colored by age group (young, blue; old, orange). (C) UMAP visualization of annotated gingival cell populations in young and old tissues shown separately. Major cell populations were identified based on canonical marker gene expression, including B cells, endothelial cells, epithelial cells, fibroblasts, macrophages, muscle progenitors, neural-like cells, neutrophils, pericytes, and T-cell subsets, including activated T cells, T helper 2 (Th2) cells, and γδ T cells. (D) Relative proportions of the annotated cell populations in young and old gingival tissues, illustrating age-associated differences in cellular composition. (E) Functional enrichment analysis of differentially expressed genes associated with aging. Gene Ontology (GO) enrichment is presented for Biological Process (BP), Cellular Component (CC), and Molecular Function (MF), alongside (F) KEGG pathway enrichment. Dot size represents gene count, while color indicates adjusted p value (p.adj). (G) Principal component analysis (PCA) of pathway-based centroids representing mitochondrial and purinergic signaling signatures in young and old gingival tissues. The plot illustrates the separation of age-associated mitochondrial and purinergic pathway profiles along PC1 and PC2.

### Aging results in altered mitochondrial gene expression, respiratory chain protein abundance, and increased oxidative stress in gingival tissues

To further characterize age-associated mitochondrial changes identified by single-cell transcriptomic analysis, we performed MitoCarta 3.0 inventory-based profiling of mitochondria-associated genes in young and old gingival tissues. MitoCarta module scores were significantly increased in old samples (Fig. 2A; p ≤ 2 × 10^−16^), indicating increased expression of mitochondrial-associated genes. This analysis confirmed age-related upregulation of genes related to mitochondrial function, oxidative phosphorylation, respiratory chain complexes, mitochondrial dynamics, and redox regulation (Fig. 2B– C), with a higher expression in the old gingiva. To validate these findings, we next examined mitochondrial protein abundance of subunits of the electron transport chain (ETC) complexes. Western blotting revealed significant increases in Atp5A (Complex V), Mt-Co1 (Complex IV), Ndufb8 (Complex I), and Sdha (Complex II) in gingival tissues derived from old compared to young mice (Fig. 2D–F). Similarly, Uqcrc2 (Complex III) and Sdhb (Complex II) showed trends toward higher abundance, besides not statistically significant. These findings indicate differential age-associated upregulation in mitochondrial ETC protein abundance. Mitochondrial abundance was further assessed by Tom20 staining in the connective tissue (Fig. 2G). Old gingival tissues exhibited increased Tom20 staining and significantly more Tom20-positive cells (Fig. 2H). Finally, OxyBlot analysis revealed stronger protein carbonylation signals in ex vivo old gingival samples, indicating increased oxidative protein damage (Fig. 2I – increased continuous smear). Collectively, these findings suggest that gingival aging involves coordinated alterations in mitochondrial metabolism with increased oxidative stress and increased ETC protein abundance, potentially supporting increased oxidative stress in gingival tissue.

**Figure 2.**
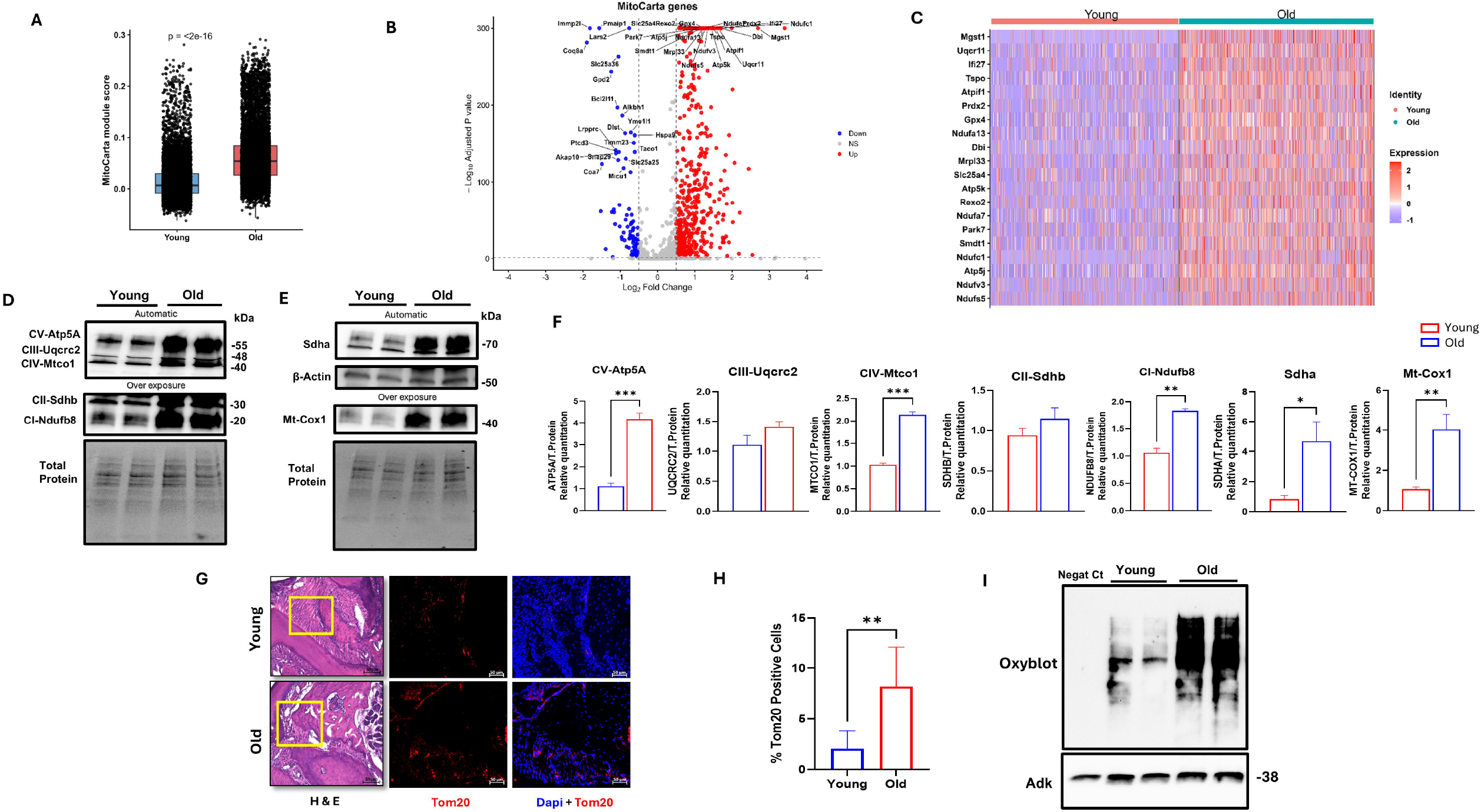
Age-associated alterations in mitochondrial programs in gingival tissues. (A) MitoCarta module scores in young and old gingival cells. Each point represents an individual cell. Box plots summarize the distribution of mitochondrial gene expression scores between age groups. Statistical significance is indicated (p < 2 × 10^−16^). (B) Volcano plot showing differential expression of MitoCarta genes between young and old gingival tissues. Red and blue indicate significantly upregulated and downregulated genes, respectively, while gray represents genes without significant differential expression. The x-axis represents log_2_ fold change, and the y-axis represents −log_10_ adjusted p value. (C) Heatmap showing the expression patterns of selected top upregulated MitoCarta genes in young and old gingival cells. Columns represent individual cells grouped by age, and rows represent mitochondrial genes. Color intensity indicates relative gene expression. (D) Representative immunoblots of mitochondrial respiratory chain complex proteins in young and old gingival tissues, including CV-Atp5A, CIII-Uqcrc2, CIV-Mtco1, CII-Sdhb, CI-Ndufb8, (E) Sdha, actin and Mt-Cox1. Total protein staining was used as a loading reference. (F) Corresponding densitometric quantification of immunoblots shown in D and E, normalized to total protein. (G) Representative histological and immunofluorescence images of young and old gingival tissues showing hematoxylin and eosin (H&E) staining, Tom20 immunofluorescence, and merged images. (H) Tom20-positive cells were quantified and expressed as a percentage of total cells. (I) Representative OxyBlot analysis of protein carbonylation in young and old gingival tissues, with the corresponding negative control. Protein carbonylation was assessed as an indicator of oxidative protein damage. Adenosine kinase (Adk) was used as a loading control. Data are presented as mean ± S.D. (*p <0.05; **p <0.01; ***p<0.001; ****p<0.0001). Images are representative of three independent experiments with similar results.

### Age-associated alterations in purinergic signaling across gingival cell populations and fibroblast states

Because our initial open-ended analysis showed enrichment if purine nucleotide metabolic process in addition to mitochondria/oxidative phosphorylation pathways, we next investigated age-associated changes of purinergic signaling-associated gene expression in young and old gingival tissues (Fig. 3A). The gene expression heatmap revealed differential age-related upregulation in genes involved in extracellular nucleotide metabolism and purinergic signaling. Differential expression analysis identified the top 10 expressed genes across annotated gingival cell populations (Fig. 3B). Among these, gap junction alpha-1 protein (*Gja1)*, encoding Connexin 43 (Cx43) showed a prominent increase in old fibroblasts (Fig.3B). The expression of *Entpd1*, also known as Cd39 and *Gja1* (Cx43) were among the top two differentially expressed genes and were selected for further examination. UMAP feature plots demonstrated increased expression of both genes in old tissues, particularly in fibroblasts (Fig. 3C). UMAP analysis identified five major fibroblast states: Adventitial, Matrix/ECM, Inflammatory, Osteolineage, and Neural-like (Fig. 3D). The distribution of young and old cells, cluster identities, and fibroblast state-associated marker gene expression are shown in Appendix Fig. 3A–C. Fibroblast-state proportions revealed a reduction in inflammatory fibroblasts and an increase in Matrix/ECM fibroblasts in old samples (Fig. 3E). State-specific analysis revealed distinct age-associated expression patterns of purinergic genes across the five fibroblast states (Fig. 3F, Appendix Fig. 3D). Notably, *Gja1* (Cx43) increased in Matrix/ECM fibroblasts, whereas other purinergic genes exhibited state-dependent differences. The UMAP feature plots further confirmed broader distributions and increased expression of *Gja1*- and *Entpd1* in old fibroblasts (Fig. 3G). To validate these findings, we performed RT-qPCR in primary isolated mouse gingival fibroblasts (mGF) ex-vivo demonstrating significantly increased *Entpd1* and *Gja1* mRNA expression in old compared with young cells (Fig. 3H). Western blot analysis also confirmed increased CD39 (ENTPD1 and Connexin 43 (Cx43/*Gja1*) protein abundance in old mGF (Fig. 3I, Appendix Fig. 4A).

**Figure 3.**
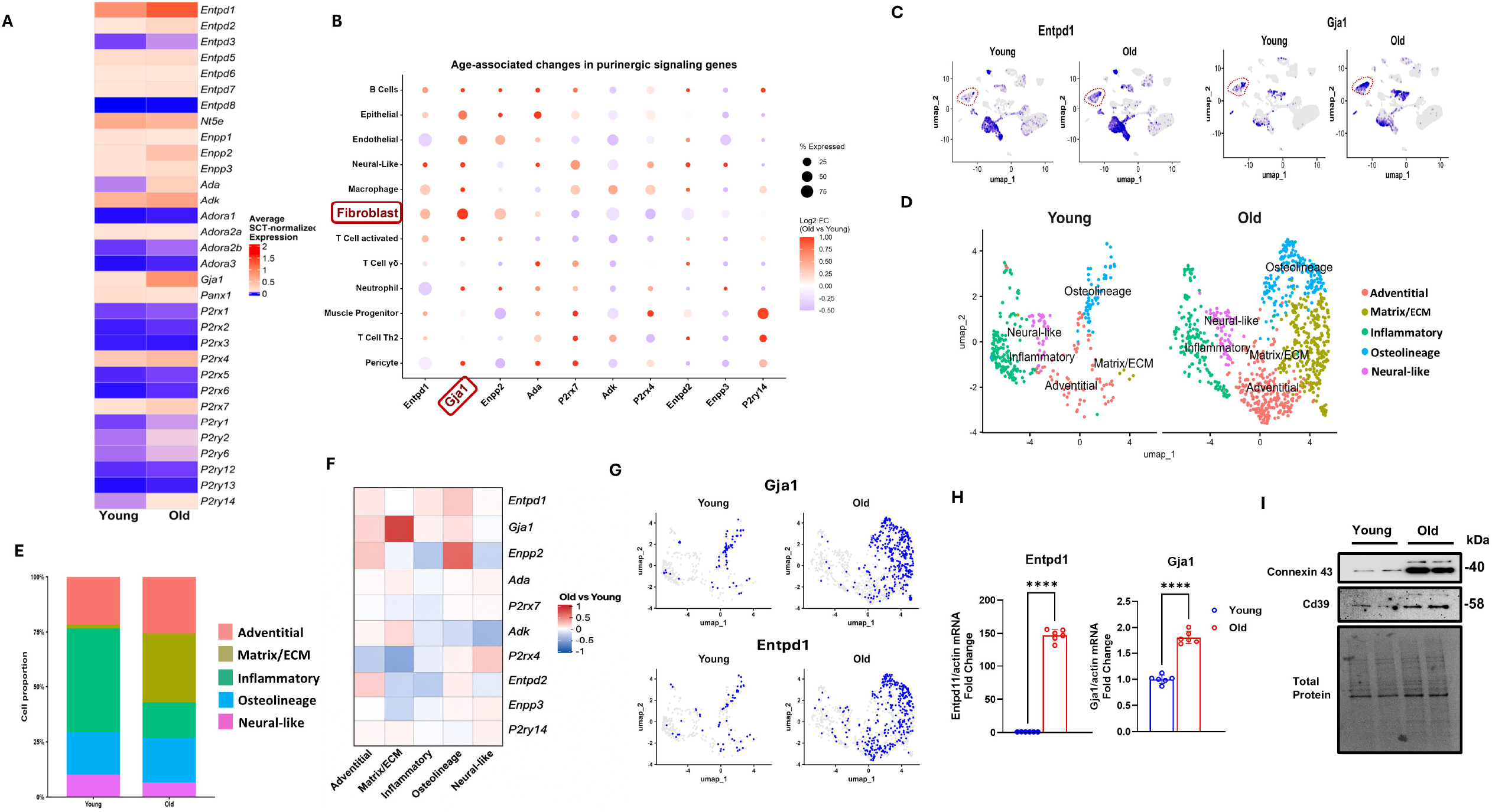
Age-associated changes in purinergic signaling across gingival cell populations and fibroblast clusters. (A) Heatmap showing average SCT-normalized expression of purinergic signaling-associated genes in young and old gingival tissues. Genes include ectonucleoside triphosphate diphosphohydrolases (Entpds), ecto-5′-nucleotidase (Nt5e/Cd73), ectonucleotide pyrophosphatases/phosphodiesterases (ENPPs), adenosine-metabolizing enzymes (Ada and Adk), adenosine receptors (Adoras), P2 receptors, connexin and pannexin channels (Gja1 and Panx1). (B) Dot plot showing age-associated changes in the expression of the selected top 10 differentially expressed purinergic signaling-associated genes across annotated gingival cell populations. Dot size represents the percentage of cells expressing each gene, while dot color indicates the log2 fold change (Old versus Young). (C) UMAP feature plots showing the expression and cellular distribution of top 2 genes (Entpd1 and Gja1) in young and old gingival tissues. (D) UMAP visualization of fibroblast clusters identified in young and old gingival tissues. Fibroblasts are classified into five transcriptional states: Adventitial, Matrix/ECM, Inflammatory, Osteolineage, and Neural-like. (E) Relative proportions of the five fibroblast subtypes in young and old gingival tissues. Stacked bars represent the percentage contribution of each subtype within the respective age group. (F) Heatmap showing age-associated differences in the expression of top 10 selected purinergic signaling-associated genes across the five fibroblast clusters. Values represent the difference in mean SCT-normalized expression between old and young cells (Old − Young). Red indicates higher expression in old cells, whereas blue indicates higher expression in young cells. (G) Representative UMAP Feature Plots showing Gja1 (Connexin 43) and Entpd 1(Cd39) expression in young and old fibroblasts. Blue indicates cells expressing the respective gene, while gray represents cells with no detectable expression. (H) RT-qPCR validation of relative mRNA expression of Entpd1 and Gja1 in mouse gingival fibroblasts (mGF) isolated from young and old mice, normalized to β-actin. (I) Representative immunoblot validation of Connexin 43 (Cx43) and Cd39 protein expression in mGF from young and old mice with the respective total protein. Data are presented as mean ± S.D. (****p<0.0001). Images are representative of four independent experiments with similar results.

**Figure 4.**
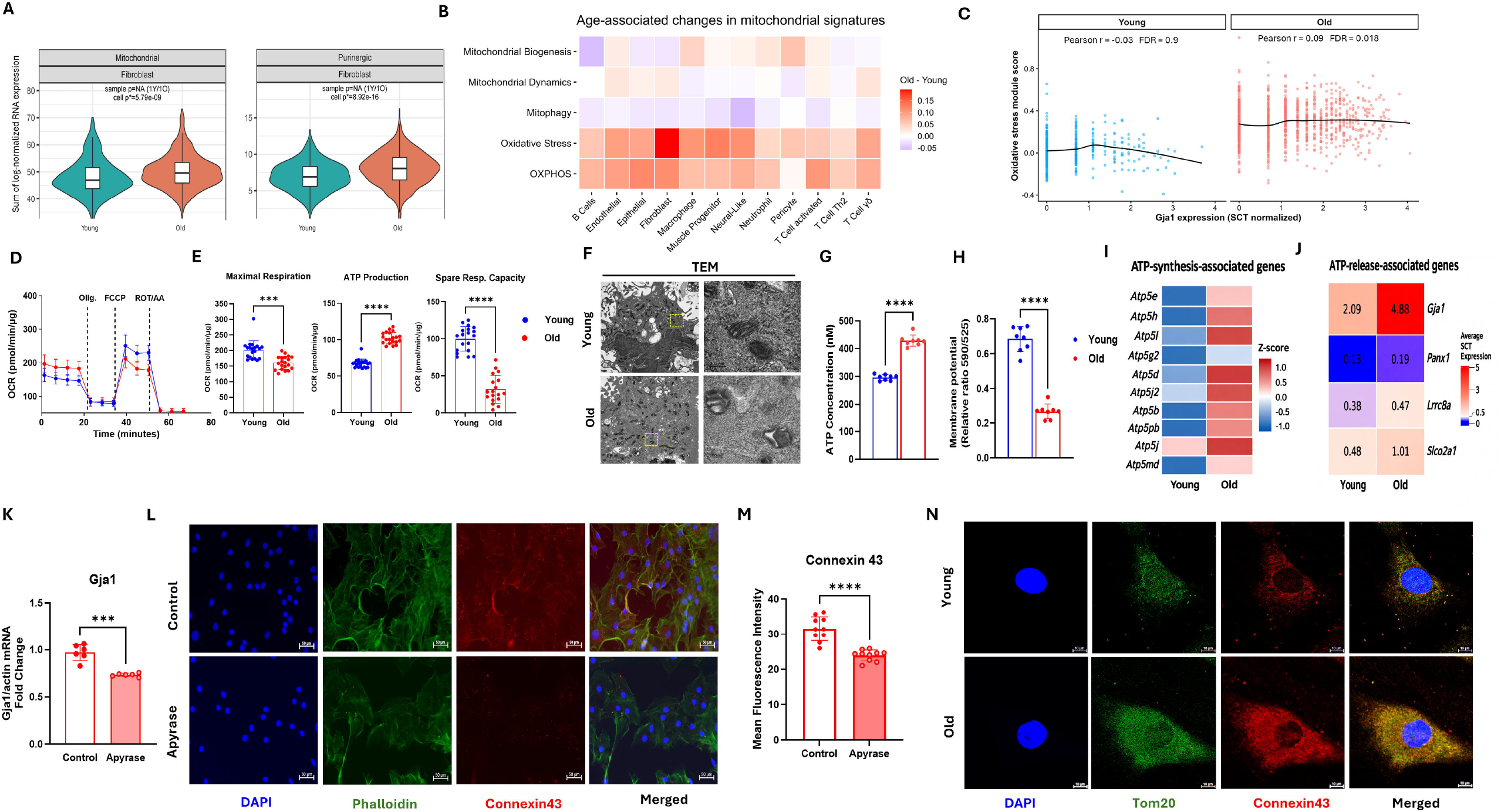
Age-associated alterations in mitochondrial function, ATP metabolism, and Connexin 43 expression in gingival tissues. (A) Violin plots of the summed expression of purinergic- and mitochondrial-associated genes in gingival fibroblasts from young and old mice, based on log-normalized RNA expression. (B) Heatmap showing age-associated differences in mitochondrial pathway signatures across annotated gingival cell populations, including mitochondrial biogenesis, mitochondrial dynamics, mitophagy, oxidative stress, and oxidative phosphorylation (OXPHOS). Values represent the difference in pathway scores between old and young tissues (Old − Young), with red indicating increased and purple indicating decreased scores in old tissues. (C) Correlation between Gja1 expression and oxidative stress module scores in young and old gingival cell populations. Gja1 expression is shown as SCT-normalized expression, and the lines represent fitted trends. (D) Mitochondrial respiration by the Seahorse mitochondrial stress test in young and old mGF. Oxygen consumption rate (OCR) was measured over time following sequential addition of oligomycin (Olig.), FCCP, and rotenone/antimycin A (ROT/AA). (E) Quantification of maximal respiration, ATP production, and spare respiratory capacity. (F) Representative transmission electron microscopy (TEM) images of young and old murine gingival fibroblast (mGF) mitochondria, illustrating age-associated ultrastructural changes. Yellow boxes indicate the regions shown at higher magnification (right pannels). (G) ATP concentration in young and old mGF. (H) Measurement of mitochondrial membrane potential in mGF, expressed as the relative fluorescence ratio of 590/525 nm. (I) Heatmap showing the relative expression of ATP synthase-associated genes in gingival fibroblasts from young and old mice. Color intensity represents Z-score-normalized gene expression, with red indicating higher relative expression and blue indicating lower relative expression. (J) Heatmap showing the average SCT-normalized expression of ATP-release-associated genes (Gja1, Panx1, Lrrc8a, and Slco2a1) in gingival fibroblasts from young and old mice. (K) Quantitative analysis of Gja1 mRNA in control and apyrase-treated old mGF, presented as relative expression. (L) Representative immunofluorescence images and (M) mean fluorescence intensity of old mGF (control x apyrase-treated) probed for phalloidin (green), Connexin 43 (red), DAPI (blue) and merged. (N) Representative immunofluorescence images of Tom20 (green), Connexin 43 (red), and DAPI (blue) staining in young and old mGF. Merged images show the spatial colocalization of Connexin 43 with Tom20-positive mitochondria, with increased Connexin 43-associated signal in old isolated mGF. Data are presented as mean ± S.D. ***p<0.001; ****p<0.0001).

Together, these findings characterize age-associated differential expression of genes related to purine nucleotide signaling with a significant increase in Cd39 and connexin 43 in the fibroblast compartment.

### Gingival aging is characterized by mitochondrial dysfunction and increased ATP levels

To further investigate the relationship between mitochondrial and purinergic pathways, we compared mitochondrial and purinergic programs in young x old fibroblasts. The summed expression of purinergic- and mitochondrial-associated genes was increased in old compared with young fibroblasts (Fig. 4A). Across gingival cell populations, mitochondrial biogenesis, dynamics, mitophagy, oxidative stress, and OXPHOS signatures differed with age. Oxidative stress and OXPHOS signatures were significantly increased in old cells, particularly fibroblasts (Fig. 4B). These signatures comprised 22, 10, and 10 genes, respectively (Appendix Table 1). Mitochondrial signatures also differed across the five fibroblast states (Appendix Fig. 4B). Following down sampling, selected purinergic genes showed heterogeneous expression across age groups and fibroblast states (Appendix Fig. 4C). *Gja1* expression was positively correlated with oxidative stress score (Fig. 4C). Among the genes used to generate the oxidative score, the top upregulated was *Nqo1* gene (NAD(P)H quinone dehydrogenase 1). So, we further examined *Nqo1* which is an antioxidant enzyme included in the oxidative stress signature. Western blotting validated significantly increased *Nqo1* protein in old mGF (Appendix Fig. 4D–E).

Seahorse mitochondrial stress assay revealed age-associated differences in OCR following sequential treatment with oligomycin, FCCP, and rotenone/antimycin A (Fig. 4D). Old fibroblasts exhibited significantly reduced maximal respiration, higher ATP production, and significantly lower spare respiratory capacity (Fig. 4E). Transmission electron microscopy also revealed age-associated damage to mitochondrial ultrastructure with increased cristae space and mitochondrial swelling in old compared to young cells (Fig. 4F). These ultrastructural changes were accompanied by higher ATP concentration in cell supernatant of old mGF (Fig. 4G), whereas mitochondrial membrane potential, assessed by the JC-10 fluorescence ratio, was substantially reduced (Fig. 4H), highly suggesting mitochondrial dysfunction (or failure). Additionally, correlation analysis revealed age-dependent positive correlations between Gja1 upregulation and selected individual oxidative stress-associated genes, including *Nqo1, Sod2, Flt1*, and *Cat* (Appendix Fig. 5A) which further indicates the attempt of the cell to respond to oxidative stress by upregulating mRNA of antioxidant response genes.

**Figure 5.**
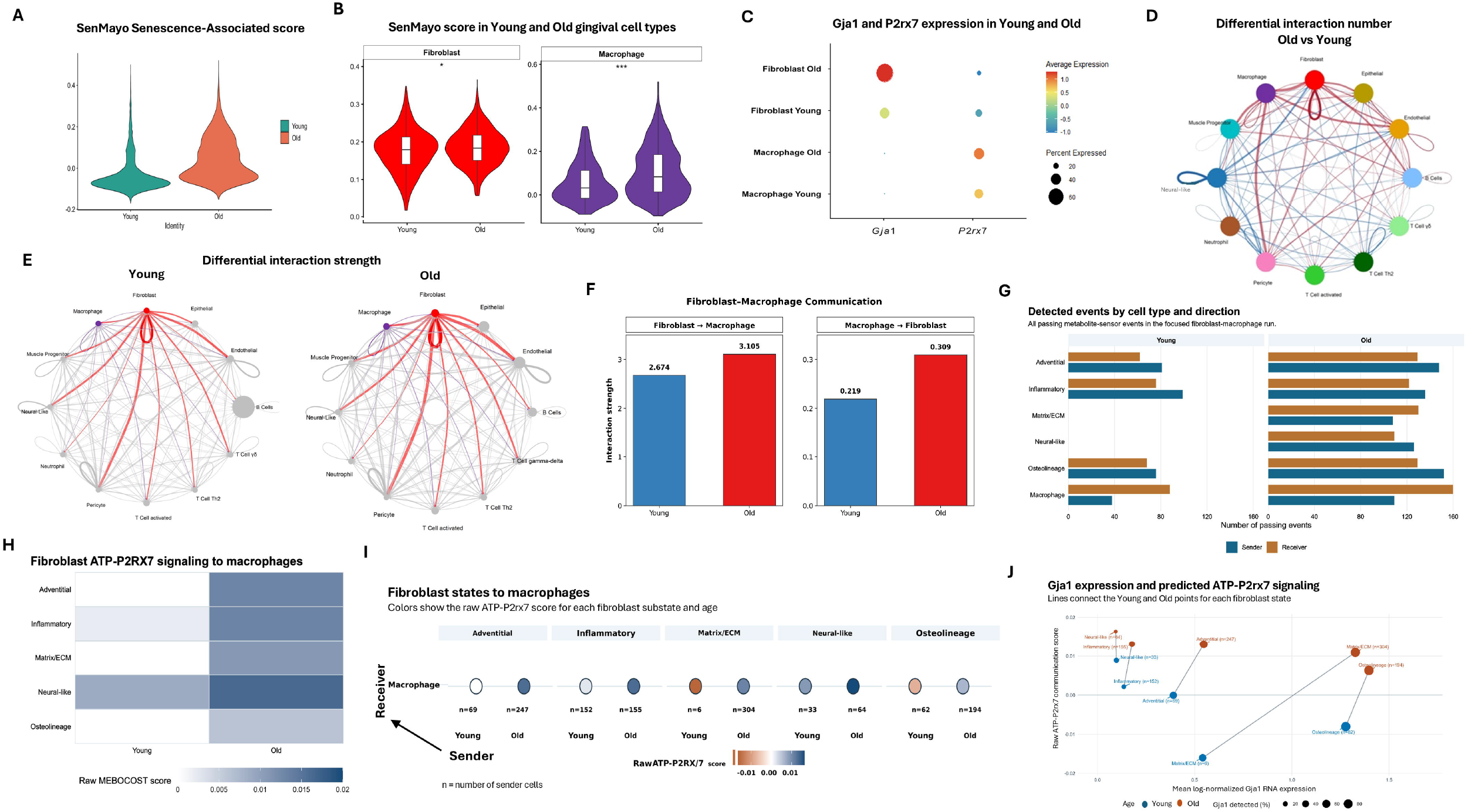
Fibroblast–macrophage crosstalk through Gja1-ATP-P2rx7 signaling in aging gingival tissues. (A) Violin plots showing SenMayo senescence-associated scores in young and old gingiva (all cells). (B) Violin plots showing SenMayo scores specifically in gingival fibroblasts and gingival macrophages from young and old mice. Statistical significance is indicated (*p < 0.05; ***p < 0.001). (C) Dot plot showing Gja1 and P2rx7 expression in young and old fibroblasts and macrophages. Dot color represents average gene expression, while dot size indicates the percentage of cells expressing each gene. (D) Circular network plot showing the differential number of predicted cell–cell interactions between old and young gingival tissue (all cells). Red edges indicate increased interaction numbers in old tissue, whereas blue edges indicate decreased interaction number. (E) Circular network plots showing differential interaction strength in young and old gingival tissue. Red edges thickness indicates greater interaction strength in old tissue, while gray edges represent the remaining interactions. (F) Predicted fibroblast–macrophage communication strength in young and old gingiva using CellChat. (G) number of detected metabolite–sensor communication events by cell type and direction in the focused fibroblast–macrophage MEBOCOST analysis. Blue bars represent sender events, and orange bars represent receiver events. (H) Heatmap of raw MEBOCOST scores for predicted ATP–P2rx7 receptor communication from individual fibroblast subtypes to macrophages in young and old gingiva. Darker blue indicates higher communication scores, while white indicates zero or negative scores. (I) Dot plot showing predicted ATP–P2rx7 receptor communication scores from individual fibroblast subtypes to macrophages in young and old gingival tissues. Each dot represents an age-specific fibroblast subtype; dot color indicates the raw ATP–P2rx7 receptor score, and dot size represents the number of sender cells. (J) Relationship between Gja1 expression and predicted ATP–P2rx7 receptor communication scores across fibroblast subtypes in young and old gingiva. The x-axis represents mean log-normalized Gja1 RNA expression, and the y-axis represents the raw ATP–P2rx7 receptor communication score. Dot size indicates the percentage of Gja1-expressing cells, and lines connect corresponding young and old fibroblast states.

We therefore examined genes associated with mitochondrial ATP synthesis and ATP release/leakage pathways. Several nuclear-encoded ATP synthase-associated genes showed higher relative expression in old fibroblasts (Fig. 4I). Among ATP-release-associated genes, *Gja1* and *Slco2a1* showed increased average expression in old compared with young fibroblasts, whereas *Panx1* and *Lrrc8a* exhibited more modest upregulation (Fig. 4J). Given the prominent age-associated increase in *Gja1* (Cx43), we investigated its relationship with extracellular nucleotide availability. Treatment of old mGF with an ecto-ATPase (Apyrase) significantly reduced *Gja1* mRNA expression (Fig. 4K), and protein Cx43 staining and mean fluorescence intensity (Fig. 4L–M). Our next step was to investigate the association of Cx43 with mitochondria. So, we examined its colocalization with Tom20, a mitochondrial outer membrane marker (Fig. 4N). Immunofluorescence confirmed increased Cx43 in old mGF with increased co-localization between Cx43 and Tom20 signals in old compared with young samples, demonstrating increased mitochondrial association with Cx43 during gingival fibroblast aging.

Collectively, these findings demonstrate age-associated mitochondrial dysfunction, altered cellular ATP homeostasis, and increased *Gja1*/Cx43 expression. The increased colocalization of Cx43 with Tom20 further suggests enhanced mitochondrial association of Cx43 in aged gingival fibroblasts, highlighting a potential link between mitochondrial dysfunction and Cx43-associated ATP release.

### Fibroblast-macrophage crosstalk via Gja1-ATP-P2rx7 pathway in aging gingiva

Age-associated alterations in mitochondrial function, oxidative stress, and ATP-release channels prompted us to examine senescence-associated gene-expression signatures and potential ATP-responsive recipient cells. So, we next evaluated the SenMayo senescence associated score. SenMayo score was higher in old compared to young gingival tissues (Fig. 5A), with fibroblasts and macrophages showing significant increases across the 12 major cell populations (Fig. 5B, Appendix Fig. 5B). We therefore focused on dissecting the fibroblast–macrophage communication. Because ATP primarily binds to P2x7 receptor in immune cells, we investigated *P2rx7* in macrophages. *Gja1* expression in fibroblasts and *P2rx7* receptor expression in macrophages concomitantly increased in old gingival samples (Fig. 5C); macrophage-derived *P2rx7* receptor expression is shown in Appendix Fig. 5C. CellChat analysis revealed age-associated differences in predicted ligand–receptor interactions in old samples (Fig. 5D). Interaction strength analysis showed altered communication patterns, including increased fibroblast self-communication (Fig. 5E). Fibroblast-to-macrophage interaction strength increased from 2.674 in young to 3.105 in old samples, while macrophage-to-fibroblast strength increased from 0.219 to 0.309 (Fig. 5F). Thus, predicted communication was stronger from fibroblasts to macrophages in both age groups.

We next used Metabolite-mediated Cell Communication Modeling by Single Cell Transcriptome (MEBOCOST) to investigate potential metabolite-mediated fibroblast–macrophage communication using our scRNA-seq data. MEBOCOST predicts how small molecules—such as lipids, amino acids, or other metabolites, such as ATP in this case—are released by “sender” cells and detected by “receiver” cells (Liu et al. 2026). Macrophages predominantly acted as receiver cells, whereas fibroblast states showed greater sender activity (Fig. 5G). Metabolite–sensor communication events were more numerous in old samples. Predicted ATP–*P2rx7* receptor communication scores were also higher in old samples across all fibroblast states (Fig. 5H). Fibroblast state-level analysis showed these differences, with dot size indicating the number of sender cells (Fig. 5I). The Matrix/ECM state had relatively few cells in young samples, reflecting the natural cellular composition of the collected tissues. Matrix/ECM and Neural-like fibroblasts showed the highest predicted ATP–*P2rx7* scores in old samples. Across fibroblast states, mean *Gja1* expression was examined in relation to raw MEBOCOST scores (Fig. 5J). Matrix/ECM and Osteolineage fibroblasts shifted from negative scores in young to positive scores in old samples, accompanied by increased mean Gja1 expression. Adventitial fibroblasts also showed increased predicted communication scores with age, while Inflammatory and Neural-like fibroblasts had positive scores in both groups, with higher scores in old samples.

Together, these findings demonstrate aging increases in senescence-associated gene-expression scores and increased fibroblast-macrophage communication. CellChat and MEBOCOST analyses suggest potential fibroblast–macrophage communication involving *Gja1*-ATP–*P2rx7* receptor signaling from fibroblast to macrophage in aging gingiva. To the best of our knowledge, this provides the first evidence that mitochondrial dysfunction in aged fibroblasts leads to ATP leakage, acting as a metabolite-mediated signal to recipient macrophages.

## Discussion

This study provides a single-cell analysis with metabolite-mediated cell-cell communication and experimental characterization of aging-associated changes in the gingival microenvironment, revealing coordinated alterations in cellular composition, mitochondrial function, oxidative stress, and ATP-release channels. Aging was accompanied by increased mitochondrial-associated gene and protein expression despite reduced respiratory capacity, altered ATP homeostasis, and changes in predicted fibroblast–macrophage communication. Aged fibroblasts showed increased *Gja1* expression co-localized in mitochondria, whereas macrophages exhibited increased *P2rx7* expression, suggesting a potential connection between fibroblast mitochondrial dysfunction, ATP leakage and nucleotide-mediated fibroblast–macrophage signaling.

Single-cell analysis revealed age-associated remodeling of the gingival cellular landscape, including increased relative representation of fibroblasts, epithelial cells, macrophages, and T cells, alongside reduced B cells. Among fibroblast states, Matrix/ECM fibroblasts increased, whereas inflammatory fibroblasts decreased in aged tissues. These changes may influence tissue remodeling and local immune responses (Furukawa et al. 2022; Liu et al. 2025). Because fibroblasts contribute to extracellular matrix maintenance and immune regulation, changes in their relative representation may influence the stromal environment and interactions with resident immune cells.

A prominent finding was the unexpected increased Mitochondrial gene and protein expression despite reduced respiratory function. MitoCarta inventory-based analysis identified increased expression of mitochondria-associated genes, while selected electron transport chain proteins and Tom20 staining were also increased in aged gingiva. Extracellular flux analysis demonstrated reduced maximal respiration, alongside higher ATP production, and alarming lower spare respiratory capacity in aged fibroblasts, accompanied by decreased mitochondrial membrane potential. Corroborating these findings, increased protein carbonylation further indicated age-associated oxidative protein damage. Combined with the ultrastructural aspect of mitochondrial swelling and increased cristae separation, these findings were strong indicatives that increased mitochondrial component abundance does not necessarily indicate improved mitochondrial performance but may in fact reflect compensatory responses to mitochondrial stress or accumulation of dysfunctional mitochondria. This suggests that mitochondria are trying to manage oxidative stress, also by upregulating antioxidant genes as observed in our scRNA-seq data. The accompanying oxidative protein damage further supports an altered mitochondrial and redox environment in aged gingival tissues (Desler et al. 2012; Guo et al. 2024; Liu et al. 2025).

ATP released from stressed or damaged cells can act as an extracellular danger signal, linking intracellular mitochondrial alterations to purinergic communication in the gingival microenvironment. In this context, *Gja1*, encoding Connexin 43 (Cx43) hemichannels, increased in aged gingival tissues, particularly in fibroblasts. Cx43 hemichannels have been implicated in ATP release under certain cellular conditions, making increased Cx43 a potential candidate pathway for nucleotide release (Kang et al. 2008; Luckprom et al. 2011). Apyrase treatment reduced *Gja1* mRNA expression and Cx43 staining in gingival fibroblasts, suggesting that extracellular nucleotide availability may be associated with regulation of Cx43 expression. Furthermore, immunofluorescence analysis revealed increased colocalization of Cx43 with the mitochondrial marker Tom20 in aged gingival samples, showing enhanced mitochondrial association of Cx43 during aging (Rodriguez-Sinovas et al. 2006). The Cx43-derived isoform GJA1-20k has been implicated in mitochondrial dynamics, biogenesis, and cellular stress responses (Basheer et al. 2018; Shimura and Shaw 2022). In human gingival fibroblasts, Cx43 hemichannels regulate ATP-associated signaling and wound-healing-related gene expression (Luckprom et al. 2011; Tarzemany et al. 2017). Cx43 hemichannels have also been implicated in mechanically induced ATP release in human periodontal ligament cells (Kanjanamekanant et al. 2014). Furthermore, Cx43 has been implicated in mitochondrial homeostasis and ATP regulation, suggesting a potential connection between Cx43-associated signaling and mitochondrial function (Rodriguez-Sinovas et al. 2006; Zhang et al. 2022). To the best of our knowledge, this is the first evidence that Cx43 hemichannels co-localize in mitochondria in aged gingival fibroblasts, which in turn are releasing more ATP.

The increased SenMayo scores in aged fibroblasts and macrophages indicate age-associated changes in senescence-related transcriptional programs, potentially influencing stromal–immune interactions (Furukawa et al. 2022; Saul et al. 2022). CellChat analysis identified increased fibroblast self-communication and stronger predicted fibroblast–macrophage communication in aged tissues, with fibroblast-to-macrophage communication exceeding the reverse direction. MEBOCOST analysis also suggested increased metabolite-mediated communication, with macrophages predominantly represented as receiver cells and fibroblast substates as senders (Jin et al. 2021; Zheng et al. 2025). Increased *P2rx7* receptor expression in aged macrophages provides a potential mechanism through which these cells may respond to extracellular ATP. *P2rx7* is an ATP-responsive purinergic receptor, and its increased expression, together with increased fibroblast *Gja1*, is consistent with a possible fibroblast-to-macrophage signaling axis (Kanjanamekanant et al. 2014). Together, these findings suggest that aging-associated increased ATP release from old fibroblasts may be accompanied by increased macrophage communication and responsiveness through higher *P2rx7* receptor expression within the gingival microenvironment.

The MEBOCOST-predicted ATP–*P2rx7* receptor interactions further highlighted aging-associated differences across all fibroblast states, particularly stronger in Matrix/ECM and Osteolineage populations. These differences suggest that aging-associated ATP release may be influenced by fibroblast state/identity rather than occurring uniformly across the fibroblast compartment. Matrix/ECM and Osteolineage fibroblasts shifted from negative scores in young samples to positive scores in old samples, accompanied by increased mean Gja1 expression. Adventitial fibroblasts also showed increased predicted communication scores with age, whereas Inflammatory and Neural-like fibroblasts exhibited positive scores in both age groups, with higher scores in old samples. These nuances confirm fibroblasts as a heterogeneous cell population but also reiterates that fibroblast-macrophage metabolite-mediated communication seems robust regardless of the fibroblast transcriptional state. It is important to recognize that these results should be interpreted with caution since CellChat and MEBOCOST provide computational predictions and do not establish ATP transfer, Cx43 hemichannel activity, or *P2rx7* receptor activation.

## Conclusions

In conclusion, our findings identify aging-associated changes in gingival cellular composition, mitochondrial function, oxidative stress, and nucleotide-release signaling. The combination of impaired mitochondrial function in aged gingiva, particularly validated in old gingival fibroblasts with increased fibroblast *Gja1*/Cx43 communication with *P2rx7* receptor-expressing macrophages suggests a potential connection between age-related mitochondrial dysfunction, ATP leakage and fibroblast–macrophage communication.

## Acknowledgments

We acknowledge the exemplary technical assistance with electron micrographs and sample processing of the Electron Microscopy and Histology Core at Augusta University. We are grateful to the Augusta University Medical College of Georgia Cell Imaging Core Facility (RRID:SCR_026799) for the availability of the Seahorse Xfe96 Analyzer and Confocal microscopes. We acknowledge the outstanding support and contribution of the Integrated Genomics Core Shared Resources at the Georgia Cancer Center, Augusta University (RRID: SCR_026483) for their assistance with single cell RNA sequencing.

## Availability of data

The scRNA-seq dataset generated in this study is available through public repository NCBI Gene Expression Omnibus (GEO). The GEO ID is GSE359157.

## Author Contributions

A.C.M. and E.S.R.J. conceived and designed the study. S.B. and T.J.L. performed the single-cell RNA-seq analysis and prepared the RNA-seq data figures. A.S. supervised the RNA-seq analysis. S.B., S.D., and M.T. performed the experiments and analyzed the data. S.B. prepared the initial manuscript draft, which was critically revised by A.C.M. and E.S.R.J. All authors critically revised and approved the final version of the manuscript.

