## Supplemental Appendix for "The aging gingiva: leaky mitochondria fuel a fibroblast-macrophage chat"



Abstract word count: 282

Main text word count: 3,455

Number of figures: 5

Number of tables: 0

Number of references: 29

**Keywords:** Cellular senescence, oxidative stress, adenosine-triphosphate, connexin 43, cell communication.



*Corresponding authors:
Ana C. Morandini
Dental College of Georgia
1120 15th Street | CB-2404F
Augusta, GA 30912
(706) 721-2582 |amorandini@augusta.edu

Erivan S. Ramos-Junior
Dental College of Georgia
1120 15th Street | CB-2404E
Augusta, GA 30912
(706) 721-2585| eramosjunior@augusta.edu

### Material and Methods

#### Animals and Experimental Design

Female C57BL/6 mice were used in this study. Animals were obtained from The Jackson Laboratory (JAX) and from an in-house breeding colony. Mice obtained from The Jackson Laboratory were allowed to acclimatize to the animal facility for one week before the start of the study. Mice were divided into two age groups: young (n = 7; 4 months old) and old (n = 7; 21–22 months old). No animals were excluded during data analysis. The sample size was based on previous pilot experiments from our lab. Animals were euthanized by carbon dioxide followed by cervical dislocation as a secondary method, and gingival tissues were collected for scRNA-seq and downstream analyses. Single-cell data were filtered using the quality-control criteria described below.

#### Single-cell RNA sequencing and data processing

Single-cell RNA sequencing was performed on gingival tissue samples obtained from young and old mice. Single-cell 3′ gene expression libraries were generated using the 10x Genomics Chromium Single Cell 3′ Gene Expression v4 workflow. Libraries were sequenced on an Illumina NovaSeq 6000 instrument using an S4 flow cell. Sequencing was performed across four lanes with a cycle configuration of 28–10–10–90. The sequencing facility targeted approximately 20,000 cells per sample and 40,000 reads per cell for gene expression profiling. Raw sequencing data were processed using Cell Ranger (version 8.0.1) with the GRCm39 mouse reference to generate gene expression matrices. Filtered feature-barcode matrices were imported into R (version 4.6.1) and analyzed using Seurat (version 5.5.1). Cells were excluded if they had fewer than 300 or more than 7,500 detected genes, fewer than 500 unique molecular identifiers (UMIs), or more than 15% mitochondrial UMIs. After quality control, 21,268 cells were retained, including 10,480 from young mice and 10,788 from old mice. Gene expression data were normalized separately for each age group using SCTransform, with mitochondrial UMI percentage regressed out. Data integration was performed using Seurat’s SCT anchor-based workflow with canonical correlation analysis, 3,000 integration features, and 30 dimensions. Principal component analysis (PCA) was performed on the integrated data. The first 32 principal components were used for graph-based clustering at a resolution of 0.4 and for uniform manifold approximation and projection (UMAP) visualization. The 22 clusters were annotated based on the expression of established cell-type-specific marker genes. Quality-control metrics and filtering criteria, principal component selection, and cell-type annotation are presented in Appendix Fig. 1A–E. Fibroblasts (351 from young mice and 1,013 from old mice) were extracted for downstream analysis. Fibroblast subpopulations were characterized based on marker gene expression and annotated as Adventitial, Matrix/ECM, Inflammatory, Osteolineage, and Neural-like fibroblasts. Differential gene expression and downstream pathway analyses were performed to characterize age-associated transcriptional changes across gingival cell populations and fibroblast states (Batan et al. 2026).

#### Bioinformatics Analysis

Gene set enrichment analysis was performed to identify significant upregulated biological pathways associated with aging. Mitochondrial-associated genes were identified using the MitoCarta 3.0 database. Module scores were calculated using the Seurat package for selected gene sets related to oxidative phosphorylation, oxidative stress, mitophagy, mitochondrial dynamics, and mitochondrial biogenesis. Cellular senescence was evaluated using the 118-gene mouse SenMayo signature, with scores calculated using the AddModuleScore function. Age-associated differences in mitochondrial and senescence-associated scores were examined across gingival cell populations and fibroblast states. Expression patterns of selected purinergic signaling genes were also evaluated across these populations.

#### Cell Culture and drug treatments

Primary murine gingival fibroblasts (mGFs) were isolated and cultured from young and old animals as previously described (Ramos-Junior et al. 2023). For cell experiments, cells were seeded the day before according to cell density and time described in figure legends. For apyrase treatment, 1U/mL Apyrase (A6410-100UN, MilliporeSigma) was used for 30 min in OptiMem.

#### RNA isolation, reverse transcription and quantitative PCR

RNA was isolated using the PureLink RNA Mini Kit, and cDNA was synthesized using SuperScript IV VILO Master Mix (Thermo Fisher Scientific). TaqMan-based qPCR was performed using Gene Expression Assays (Applied Biosystems, Thermo Fisher Scientific) for *Gja1* (Mm00439105_m1) and *Entpd1* (Mm00515447_m1). Relative gene expression was determined using the $\Delta\Delta$Ct method with *Actb* (Mm02619580_g1) as the reference gene, as previously described (Ramos-Junior et al. 2023).

#### Western Blotting

Protein expression was performed by Western blotting using RIPA buffer, followed by SDS-PAGE and transfer onto Nitrocellulose membranes. Membranes were incubated with the indicated primary antibodies, followed by appropriate horseradish peroxidase (HRP)-conjugated secondary antibodies. Protein bands were detected by chemiluminescence, and densitometric analysis was performed using Image Lab software (Bio-Rad), as previously described (Dawson et al. 2026). Uncropped immunoblots are provided in Appendix Figure 2.

#### Immunofluorescence Staining

Gingival tissue sections were subjected to immunofluorescence for Tom20 expression. Primary mGFs were stained for Tom20 and Connexin 43. Primary antibodies against Connexin 43 (1:100; #3512S, Cell Signaling Technology, Beverly, MA, USA) and Tom20 (1:100; #11802-1-AP, Proteintech, Rosemont, IL, USA) were used. Secondary antibody for immunofluorescence Alexa Fluor 680-conjugated goat anti-rabbit IgG (H+L), highly cross-adsorbed (1:400; #A-21109, Invitrogen, Thermo Fisher Scientific). F-actin was visualized using Alexa Fluor 488 Phalloidin (1:600; #A12379, Invitrogen, Thermo Fisher Scientific), and nuclei were counterstained with DAPI. Samples were mounted using VECTASHIELD Antifade Mounting Medium (#H-1200, Vector Laboratories).

#### Immunoblot Antibodies

The following primary antibodies were used: Primary (Abcam, Cambridge, MA, USA): Anti-Cd39 (1:1,000, ab108248); Anti-Nqo1 (1:1000, ab80588); Total OXPHOS Rodent WB Antibody Cocktail (1:1,000; ab110413), containing antibodies against Ndufb8 (Complex I, (ab110242)), Sdhb (Complex II, (ab14714)), Uqcrc2 (Complex III, (ab14745)), Mt-Co1 (Complex IV, (ab14705)), and Atp5A (Complex V, (ab14748)); and MitoBiogenesis™ Western Blot Cocktail (1:1,000; ab123545), containing antibodies against Sdha (Complex II, (ab14715)), Mt-Co1 (Complex IV, (ab14705)), and β-actin (ab8224). Primary (Cell Signaling, Beverly, MA, USA): Connexin 43 (1:1,000; #3512S). Secondary antibodies: HRP-linked anti-mouse IgG (1:1,000; #7076) and HRP-linked anti-rabbit IgG (1:3,000; #7074) and were obtained from Cell Signaling Technology.

#### OxyBlot Analysis

Protein carbonylation was assessed using the OxyBlot Protein Oxidation Detection Kit (S7150; MilliporeSigma) according to the manufacturer's instructions. Protein oxidation was detected by immunoblotting of carbonyl groups, which serve as markers of oxidative protein damage.

#### ATP luminescence assay

ATP was quantified using CellTiter-Glo 2.0 Luminescence Assay (#G9242, Promega) according to the manufacturer’s instructions. Cells were seeded in white, opaque 96-well plates. Plates were equilibrated to room temperature for 30 minutes. CellTiter-Glo 2.0 Reagent (100 µL) was added to each well containing 100 µL of cell suspension or culture medium (background control). Plates were shaken for 2 minutes and incubated at room temperature for 10 minutes before luminescence was measured using a plate-reading luminometer. Background luminescence was subtracted, and ATP concentrations were determined using a standard curve generated from serially diluted ATP standards.

#### Mitochondrial membrane potential

Mitochondrial membrane potential was assessed using the Cell Meter™ JC-10 Mitochondrial Membrane Potential Assay Kit (AAT Bioquest), as previously described (Ramos-Junior et al. 2023). Briefly, cells were incubated with JC-10 dye for 30 minutes at 37°C, and fluorescence was measured using a Synergy H1 plate reader (BioTek) at excitation/emission wavelengths of 490/525 nm and 540/590 nm. Mitochondrial membrane potential was expressed as the 590/525 nm fluorescence ratio.

#### Transmission Electron Microscopy

Gingival fibroblasts were fixed in paraformaldehyde and glutaraldehyde, postfixed with osmium tetroxide, dehydrated, and embedded in Epon–Araldite resin. Ultrathin sections (80 nm) were stained with uranyl acetate and lead citrate and examined using a JEM-1400Flash transmission electron microscope (JEOL USA Inc.) at 120 kV, as previously described (Morandini et al. 2025).

#### Extracellular flux Assay

Mitochondrial function in mGFs was assessed using a Seahorse XFe96 Extracellular Flux Analyzer, as previously described (Morandini et al. 2025). Briefly, $2.4 \times 10^4$ cells were seeded in Seahorse XF Cell Culture Microplates and the Mito Stress Test was performed using oligomycin, FCCP, and rotenone/antimycin A according to the manufacturer’s recommendations. OCR was measured and normalized to total protein per well using the BCA assay. Mitochondrial parameters were calculated using Seahorse Wave software.

#### SenMayo Senescence Score Analysis

Cellular senescence-associated gene expression was evaluated using the mouse SenMayo gene signature (118 genes) (Saul et al. 2022). Senescence scores were calculated for individual cells using the AddModuleScore() function in Seurat (v5.5.1). Scores were compared between young and old gingival cell populations, with particular emphasis on fibroblasts and macrophages, to assess age-associated changes in senescence-related transcriptional activity.

#### Cell–Cell Communication Analysis

Cell–cell communication analysis was performed using the CellChat R package to investigate potential intercellular signaling networks in young and old gingival tissues (Jin et al. 2021). Separate CellChat objects were generated using normalized single-cell RNA-sequencing data, cell-type annotations, and the mouse-specific CellChatDB database. Predicted ligand–receptor interactions and communication strengths were analyzed and compared between age groups to identify age-associated differences in intercellular communication.

#### Metabolite-mediated Cell Communication (MEBOCOST) analysis of fibroblast-to-macrophage communication

Fibroblast-to-macrophage communication in young and old mouse was inferred using MEBOCOST v1.2.2 (Zheng et al. 2025) with the mouse reference database. RNA counts were normalized to 10,000 UMIs per cell. Cells were grouped by age and fibroblast states or macrophage identity. Within each age group, the raw ATP (HMDB0000538)–*P2rx7* score was the product of the mean sender ATP proxy and mean receiver *P2rx7* expression. The per-cell ATP proxy was the difference between mean expression of genes associated with ATP-producing and ATP-consuming reactions. Interactions were retained if the score was nonnegative; both groups contained at least 50 cells, and more than 15% of cells in each group exceeded the corresponding ATP proxy or sensor expression cutoff. These cutoffs were the run-specific 25th percentiles of positive values. Significance was assessed using 1,000 cell-label permutations with Benjamini–Hochberg correction (FDR $< 0.05$). Scores were compared descriptively between ages.

#### Statistical Analysis

Statistical analyses of experimental data were performed using GraphPad Prism version 10 (GraphPad Software, San Diego, CA, USA). Data are presented as mean $\pm$ SD and were analyzed using ANOVA followed by appropriate multiple-comparison tests. Single-cell RNA-sequencing analyses were performed in R using Seurat and CellChat, with statistical methods applied as implemented in the respective packages. The statistical tests and significance criteria used for individual analyses are described in the corresponding methods and figure legends. Statistical significance was defined as $p < 0.05$.

**Appendix Table 1. Gene signatures used for module scoring**

| Gene signature | Number of genes | Genes |
| --- | --- | --- |
| **Oxidative stress** | 22 | *Nfe2l2, Hmox1, Nqo1, Gclc, Gclm, Sod1, Sod2, Cat, Gpx1, Gpx3, Prdx1, Prdx2, Prdx3, Prdx4, Prdx5, Prdx6, Txn1, Txn2, Txnrd1, Srxn1, Fth1, Ftl1* |
| **Oxidative phosphorylation (OXPHOS)** | 10 | *Ndufs7, Ndufs8, Ndufv1, Ndufa13, Ndufb10, Ndufs1, Cox4i1, Cox5a, Sdha, Uqcrc1* |
| **Mitophagy** | 10 | *Pink1, Prkn, Fundc1, Nipsnap1, Nipsnap2, Pgam5, Bcl2l13, Vps13d, Nbr1, Snap29* |

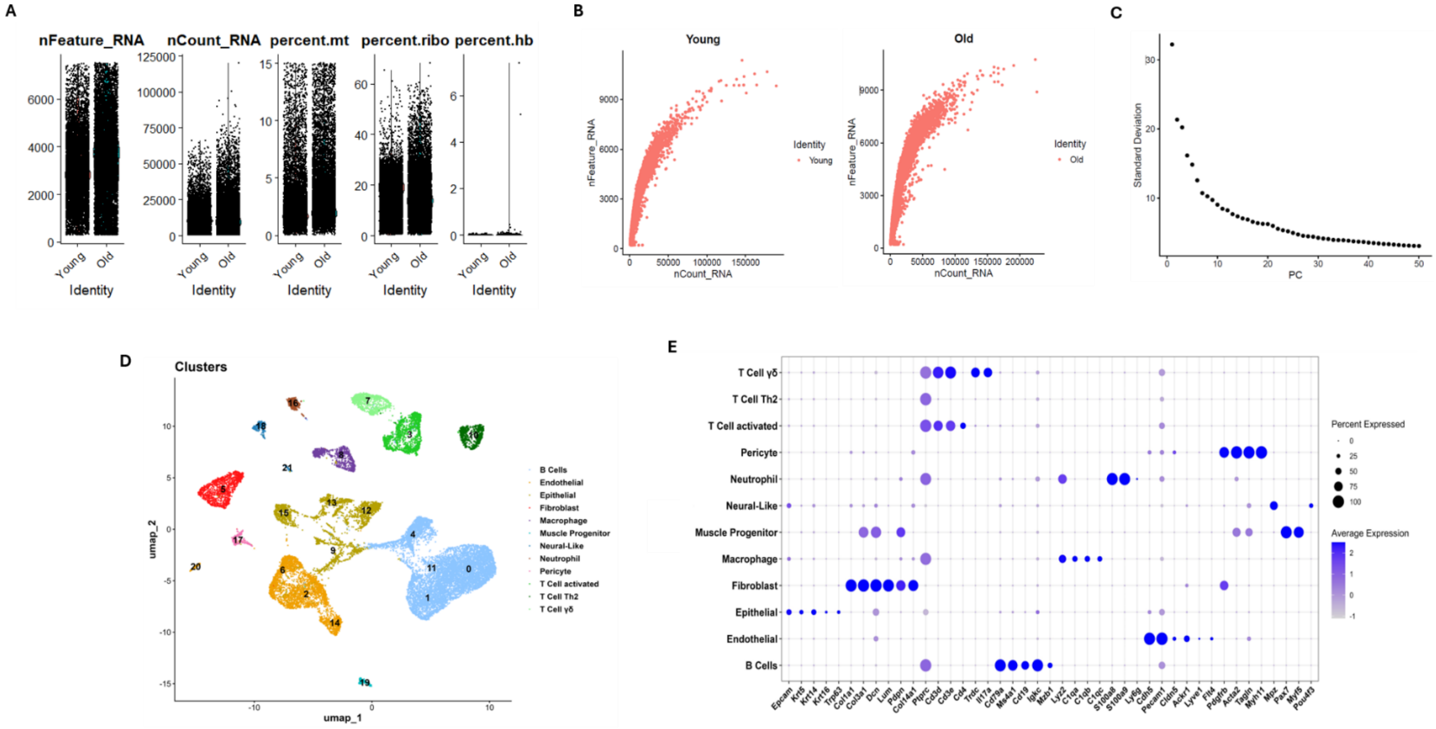


**Appendix Figure 1. Quality control, principal component selection, and cell-type annotation of gingival single-cell RNA sequencing data.** (A) Violin plots showing the distributions of detected genes (nFeature_RNA), total RNA counts (nCount_RNA), mitochondrial gene percentage (percent.mt), ribosomal gene percentage (percent.ribo), and hemoglobin gene percentage (percent.hb) in young and old gingival samples before quality-control filtering. (B) Scatter plots showing the relationship between total RNA counts and the number of detected genes in young and old samples before filtering. (C) Elbow plot showing the standard deviation of principal components (PCs), used to guide PC selection for downstream analysis. (D) UMAP visualization showing the unsupervised clustering of gingival cells and the corresponding cell-type annotations. (E) Dot plot showing the expression of representative marker genes across the annotated gingival cell populations. Dot size indicates the percentage of cells expressing each gene, and color intensity represents average gene expression.

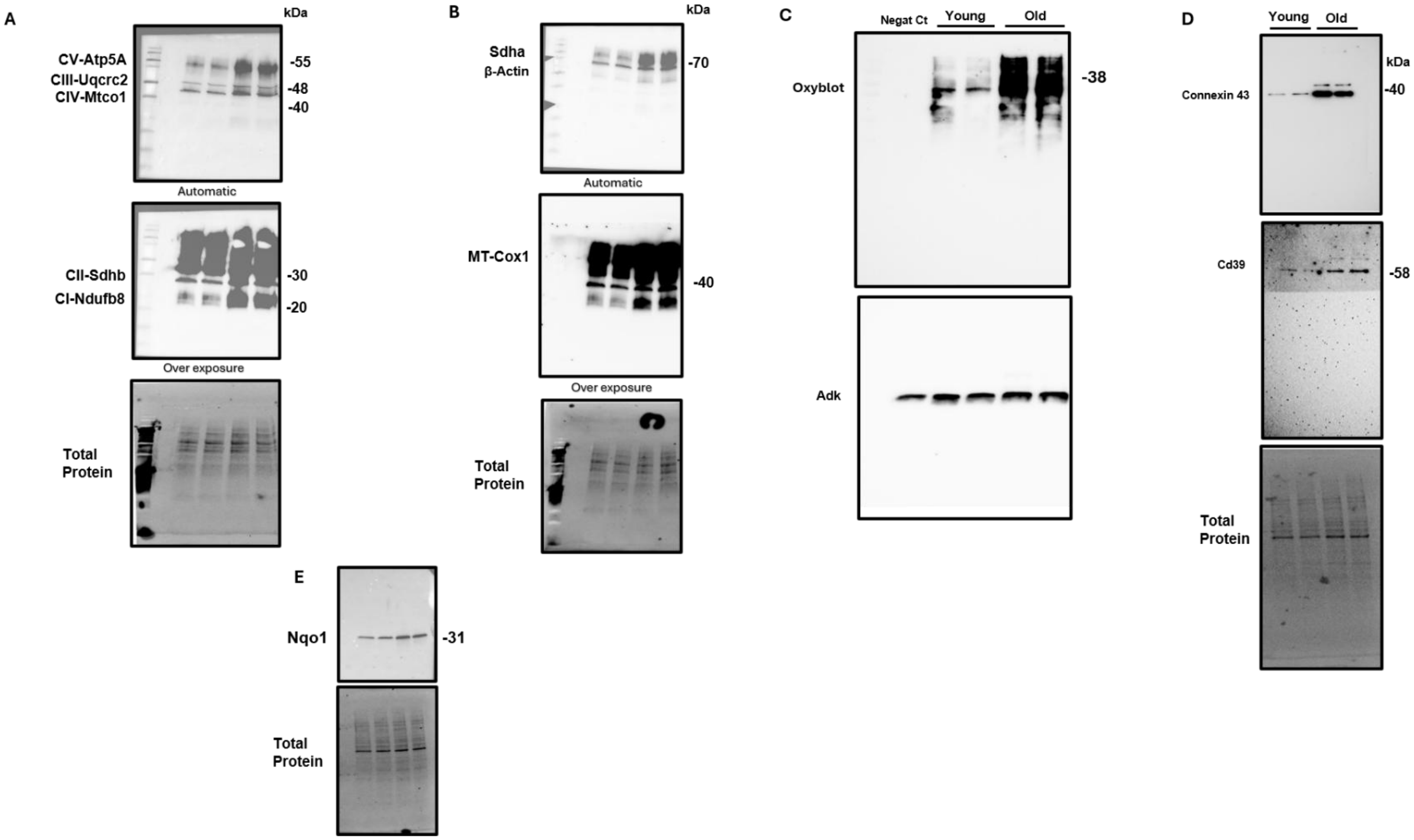



**Appendix Figure 2. Uncropped immunoblots.** (A) Representative uncropped immunoblots showing mitochondrial electron transport chain (ETC) protein abundance in young and old gingival tissue samples. The upper panel shows automatic exposure for Atp5A (Complex V), Uqrc2 (Complex III), and Mt-Co1 (Complex IV). The lower panel shows overexposure for visualization of Sdhb (Complex II) and Ndufb8 (Complex I). Total protein imaging is shown below the corresponding immunoblots as a loading reference. (B) Representative immunoblots showing Sdha (Complex II), β-actin, using automatic exposure and Mt-Co1 (Complex IV) after overexposure of young and old gingival tissue samples. Total protein is shown below the corresponding immunoblots as a loading control. (C) OxyBlot image showing protein carbonylation in young and old gingival tissue samples. The negative control (Neg Ct) is included in the first lane. An accompanying immunoblot for adenosine kinase (Adk) is shown below as a loading control. (D) Representative immunoblots showing Connexin 43 and Cd39 protein abundance in young and old murine gingival fibroblasts. Total protein is shown below the corresponding immunoblots. (E) Nqo1 representative immunoblots in in young and old murine gingival fibroblasts with the respective total protein loading. Molecular weight markers are indicated in kDa.

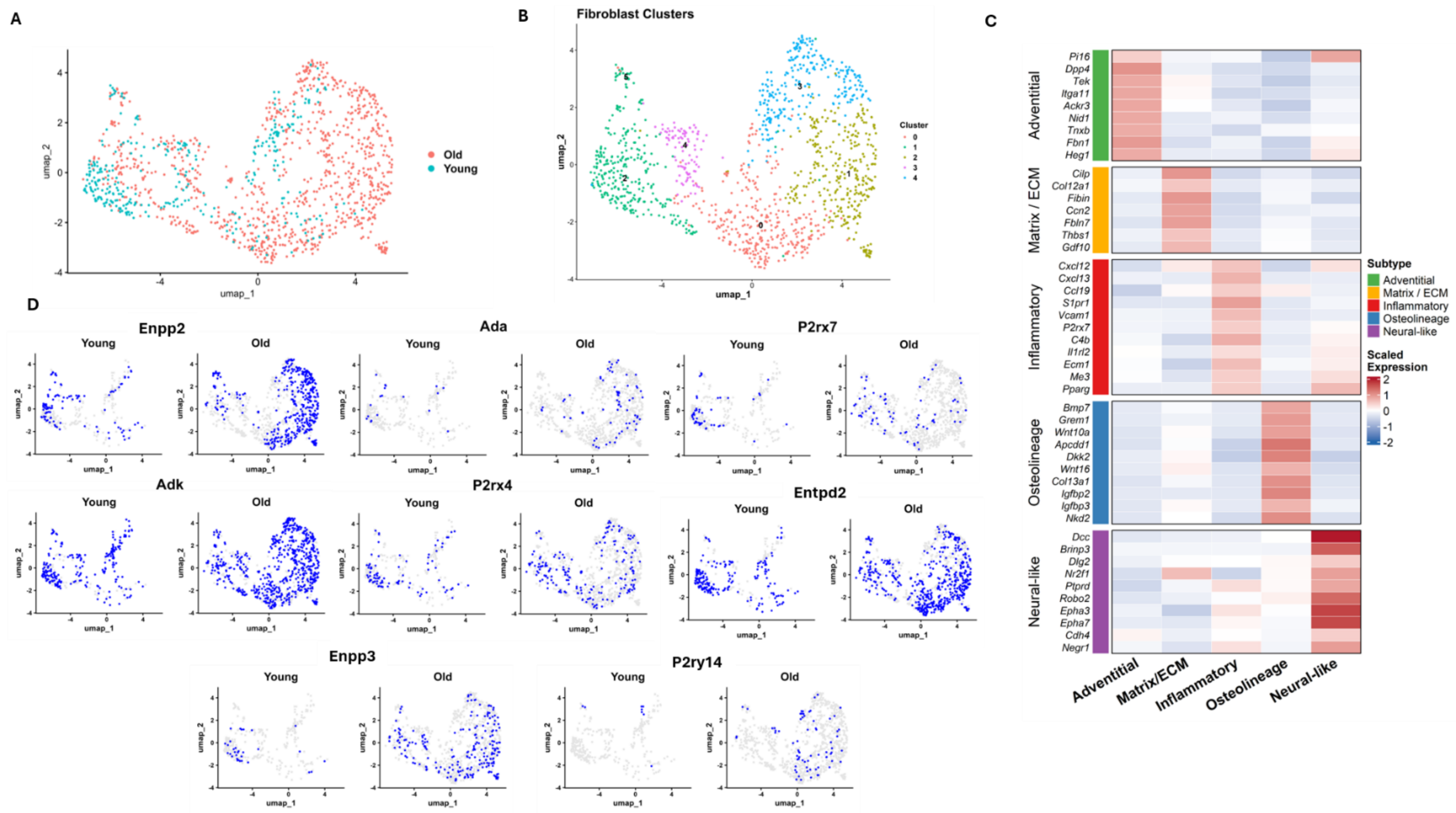


**Appendix Figure 3. Age-specific fibroblast distribution, subcluster identification, and purinergic signaling-related gene expression in gingival tissues.** (A) UMAP visualization of the distribution of young and old gingival fibroblasts across the integrated fibroblast dataset. (B) UMAP visualization of the five identified fibroblast clusters. (C) Heatmap showing the expression of representative marker genes used to characterize the five fibroblast subclusters: Adventitial, Matrix/ECM, Inflammatory, Osteolineage, and Neural-like fibroblasts. The color scale represents scaled gene expression. (D) UMAP feature plots of the expression patterns of selected purinergic signaling-associated genes (Enpp2, Ada, P2rx7, Adk, P2rx4, Entpd2, Enpp3, and P2ry14) in young and old fibroblast clusters. Blue indicates positive gene expression, while gray indicates cells with no expression.

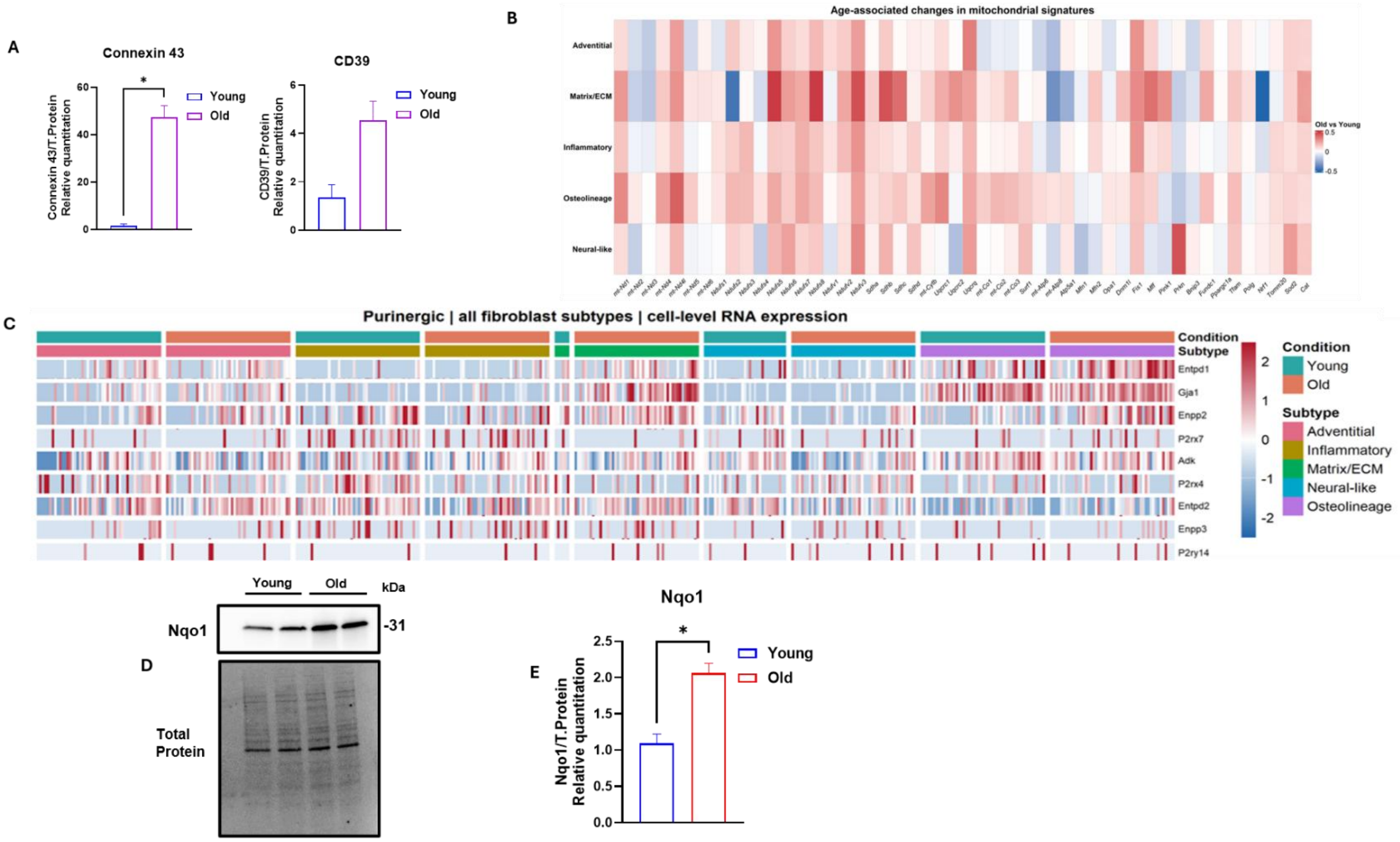


**Appendix Figure 4. Age-associated changes in mitochondrial signatures, purinergic gene expression, and NqO1 protein abundance in murine gingival fibroblasts.** (A) Densitometric quantification of Connexin 43 and Cd39 protein abundance in young and old gingival tissues, normalized to total protein. Statistical significance is indicated ($*p < 0.05$). (B) Heatmap showing age-associated differences in mitochondrial gene-expression signatures across the five gingival fibroblast states: Adventitial, Matrix/ECM, Inflammatory, Osteolineage, and Neural-like. Values represent the difference between old and young groups (Old − Young), with red indicating increased and blue indicating decreased expression in old tissues. (C) Heatmap of cell-level expression of selected purinergic signaling-associated genes (Entpd1, Gja1, Enpp2, P2rx7, Adk, P2rx4, Entpd2, Enpp3, and P2ry14) across downsampled gingival fibroblast states from young and old mice, grouped by fibroblast subtype. The upper annotation bars indicate age group and fibroblast subtype. Color intensity represents scaled gene expression per condition (Young x Old). (D) Representative immunoblot showing NqO1 protein expression in young and old primary murine gingival fibroblasts with the respective (E) densitometric quantification normalized to total protein. Data are presented as mean ± S.D. ($*p < 0.05$) of two replicates per group. Images are representative of two independent experiments with similar results.

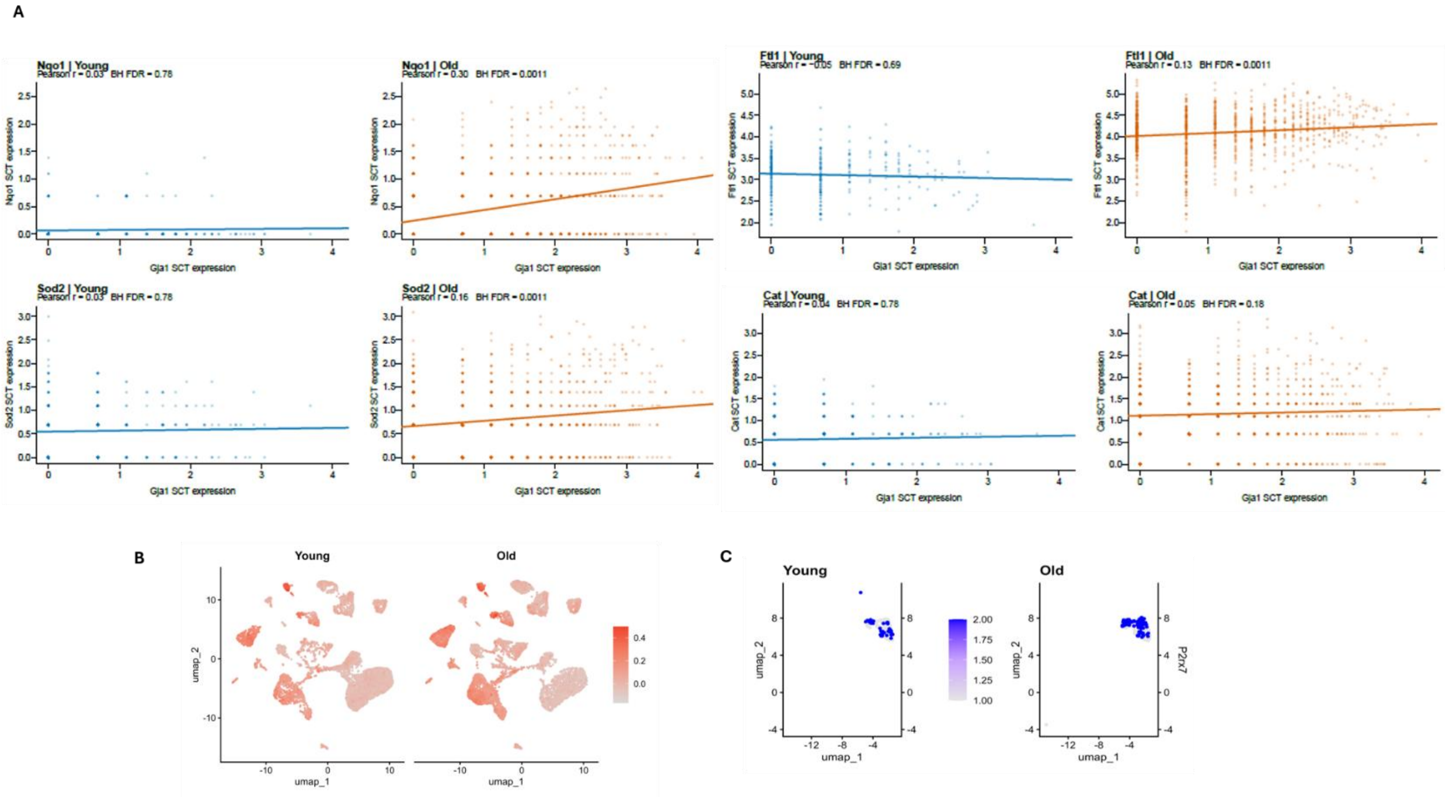


**Appendix Figure 5. Association of *Gja1* mRNA expression with oxidative stress-associated genes and age-related changes in senescence-associated scores with macrophage *P2rx7* mRNA expression.** (A) Scatter plots showing the correlation between Gja1 mRNA expression and the expression of four oxidative stress-associated genes (Nqo1, Fth1, Sod2, and Cat) in young and old gingival fibroblasts. These genes were selected from the 22-gene oxidative stress signature used for module score calculation. Correlations were assessed separately in young and old samples using Pearson correlation coefficients. Each dot represents an individual cell, and solid lines indicate the fitted linear regression. Pearson correlation coefficients (r) and Benjamini–Hochberg (BH)-adjusted false discovery rates (FDR) are indicated in each plot. (B) UMAP feature plots of the distribution of senescence-associated scores across young and old gingival cells. Color intensity represents the relative module score. (C) UMAP feature plots showing P2rx7 receptor mRNA expression in young and old gingival macrophage cluster. Color intensity represents relative P2rx7 mRNA expression.
